# Co-translationally imported mitochondrial proteins are sensitive to synonymous codon changes

**DOI:** 10.64898/2026.12.18.775320

**Authors:** Maria V. McSharry, Helen Sakharova, Liana F. Lareau

## Abstract

Synonymous codon substitutions are often viewed as neutral, but changes to a coding sequence can affect many aspects of a gene’s expression and function. Common codons are translated more quickly, and changes in translation speed can affect protein output, mRNA half-life, and co-translational protein folding and localization. Here, we investigated surprising functional consequences from changes to the codon sequences of nuclear-encoded mitochondrial proteins in yeast. We carried out comprehensive deep mutational scanning of six of these genes, introducing thousands of individual synonymous edits at endogenous loci and measuring fitness effects in a competitive growth screen. We found 172 substitutions at 124 positions with significant effects on fitness. Strikingly, many of the impactful variants fell within specific small regions of the genes, suggesting unknown functional elements. Although some variants could affect the speed of translation of sequences important for co-translational import of these mitochondrial proteins, changes in codon optimality did not show a clear pattern of association with changes in fitness. We investigated the molecular consequences of a single synonymous substitution within a region sensitive to changes in the gene encoding the mitochondrial Hsp70 (*SSC1*). We identified changes in the expression of genes associated with stress responses, indicating that a single synonymous substitution is able to cause broad changes in cell physiology. In all, our results indicate surprising constraints on the sequences encoding mitochondrial proteins, pointing to important roles of nucleotide sequence in proper protein localization or translation.

## Introduction

The genetic code is degenerate, with multiple codons encoding one amino acid. Consequently, the number of ways that the entire yeast transcriptome could be re-designed is staggering; PGK1, a 416-amino-acid yeast protein, can be encoded 10^212^ different ways. In practice, there are more limitations on protein recoding than the combinatorics of the 61-codon deck. Most synonymous substitutions are expected to be nearly neutral, with no large effect on cellular fitness (Kimura, 1977), but codon choice can affect all aspects of an mRNA’s fate (Chaney and Clark, 2015; Plotkin and Kudla, 2011). Recent controversial results even suggest that most synonymous mutations are not neutral (Shen *et al*., 2022; Kruglyak *et al*., 2023). Neutral or not, empirically, codon optimization greatly improves expression of exogenous sequences, but the exact constraints on optimal codon choice are still elusive.

Genomes exhibit strong codon bias, using codons with unequal frequencies (Bennetzen and Hall, 1982; Grantham *et al*., 1980; Sharp and Li, 1987; Hershberg and Petrov, 2008; Plotkin and Kudla, 2011). The unequal use of codons is accompanied by unequal availability of their cognate tRNAs, seen in tRNA gene copy number and in cellular tRNA pool size (Ikemura, 1981, 1982). The result of this relationship is that preferred codons are translated more quickly and accurately (Sørensen *et al*., 1989; Novoa and Ribas de Pouplana, 2012; Stadler and Fire, 2011; Lareau *et al*., 2014; Akashi, 1994; Sun and Zhang, 2022), and consequently, codons are not wholly interchangeable.

Despite strong preferences for some codons over others, natural genes do incorporate both rare and preferred codons (Sharp *et al*., 1986). Preferred codons lead to higher protein output, and in yeast, proteins that are in high demand are particularly likely to be encoded by preferred codons, but high output is not necessary for all genes (Hoekema *et al*., 1987; Akashi, 2003; Ghaemmaghami *et al*., 2003). The use of rare codons could result from a lack of selective pressure on codon choice, but in some cases there could be selective pressure for particular functions (Bulmer, 1991; Zhou *et al*., 2013; Chaney *et al*., 2017; Komar *et al*., 1999; Zhang *et al*., 2009; Tuller *et al*., 2010). Efforts to design sequences for heterologous systems often employ the most abundant codons, and this can lead to high output, but simple codon optimization may miss nuances of natural sequences.

Codon substitutions directly affect translation by changing the speed of decoding by the ribosome, and the speed of decoding directly affects protein output. Although theoretical models suggested that translation initiation is the rate-limiting step of protein production and that the speed of translation elongation should not affect protein output for most genes (Shah *et al*., 2013), recent work has established a direct connection between elongation and the amount of protein produced. Slow motion of the ribosome leads to faster turnover of mRNA, reducing total protein production (Presnyak *et al*., 2015; Bazzini *et al*., 2016; Narula *et al*., 2019; Buschauer *et al*., 2020). Slow decoding also more directly affects the rate of protein production per mRNA, suggesting the existence of some as-yet-uncharacterized mechanism limiting initiation on mRNAs with poor codons and slow elongation (Tunney *et al*., 2018; Lyons *et al*., 2026; Barrington *et al*., 2023; Lyu *et al*., 2021; Seephetdee *et al*., 2026).

Translation assays have shown that codon usage influences the timing and progression of co-translational folding (Buhr *et al*., 2016; Kim *et al*., 2015; Yu *et al*., 2015). The resulting changes in protein conformation can compromise protein stability and solubility, substrate specificity, and enzyme activity (Kimchi-Sarfaty *et al*., 2007; Walsh *et al*., 2020; Kirchner *et al*., 2017; Jiang *et al*., 2023). Particular constraints on translation can arise from proteins that must be localized co-translationally, such as proteins that are translated at the ER surface for co-translational membrane insertion or translated at the mitochondrial surface for co-translational import into mitochondria (Jan *et al*., 2014; Williams *et al*., 2014; Pechmann *et al*., 2014; Tsuboi *et al*., 2020).

Of course, the nucleotide change that would change a codon could also have consequences upstream of the process of translation. A substitution can alter transcription by changing chromatin structure or creating cryptic promoters or binding sites (Zhou *et al*., 2016; Rodriguez *et al*., 2024; Stergachis *et al*., 2013). It can create or disrupt binding sites for the splicing machinery and other RNA-binding proteins, altering transcript processing (Pagani *et al*., 2005; Mueller *et al*., 2015; Findlay *et al*., 2018), and it can directly affect mRNA secondary structure (Goodman *et al*., 2013; Nackley *et al*., 2006; Kudla *et al*., 2009). Codon substitutions can thus act at any point from chromatin to the folded protein, and these consequences can ultimately change cellular fitness (Agashe *et al*., 2013; She and Jarosz, 2018).

We recently investigated the fitness consequences of codon choice, using a Cas9-retron editing strategy to experimentally test thousands of single synonymous substitutions across 1200 yeast genes (Sakharova and Lareau, 2025). Our screen identified approximately 200 positions at which codon changes affected fitness. We combined this with a neural network that learns preferences for fast or slow decoding at individual positions based only on protein sequence and structure. Notably, the computational predictions of codon choice were particularly accurate for genes whose proteins localize to mitochondria, and the model found a signature of slow codon usage near the mitochondrial targeting sequences of these genes. This same category, proteins that function within the mitochondria, was the sole enriched term among genes with fitness effects in the genome-wide experiment. We found fitness effects from mutations from six genes in this category, out of only seven included in the experiment. Our broad but shallow survey screened just a handful of positions in each gene and identified one or two consequential mutations in each gene, providing a tantalizing hint of functional consequences.

In the current study, we performed a comprehensive deep mutational scanning screen of these six nuclear-encoded mitochondrial proteins to define the contexts in which codon choice affects function. We introduced all feasible synonymous codon substitutions at their endogenous positions. Using a competition-based growth assay, we identified 172 synonymous substitutions with positive or negative effects on fitness. We found that many of the impactful mutations clustered in small windows of sequence within a gene. We followed up to investigate the molecular consequences of a fitness-altering substitution in the gene *SSC1*, which encodes a mitochondrial Hsp70-family chaperone and caused fitness defects in both studies. We identified changes in the expression of genes associated with stress responses, indicating that a single synonymous substitution is able to cause broad changes in cell physiology. Our results point to an important role of the precise coding sequence of mitochondrial proteins.

## Results

### A pooled screen for fitness effects of synonymous substitutions

To measure the fitness effects of synonymous codon changes in *S. cerevisiae*, we designed a Cas9-retron-based library targeting the six mitochondrial genes our lab previously identified as sensitive to codon changes (Sakharova and Lareau, 2025). The CRISPEY system tethers multi-copy single-stranded DNA donors (msDNA) at the target site, allowing direct editing of endogenous loci with high efficiency (Sharon *et al*., 2018). It couples a guide RNA and donor template on a single plasmid, so sequencing the plasmid pool identifies which variants are present in a population (Figure 1A).

**Figure 1:**
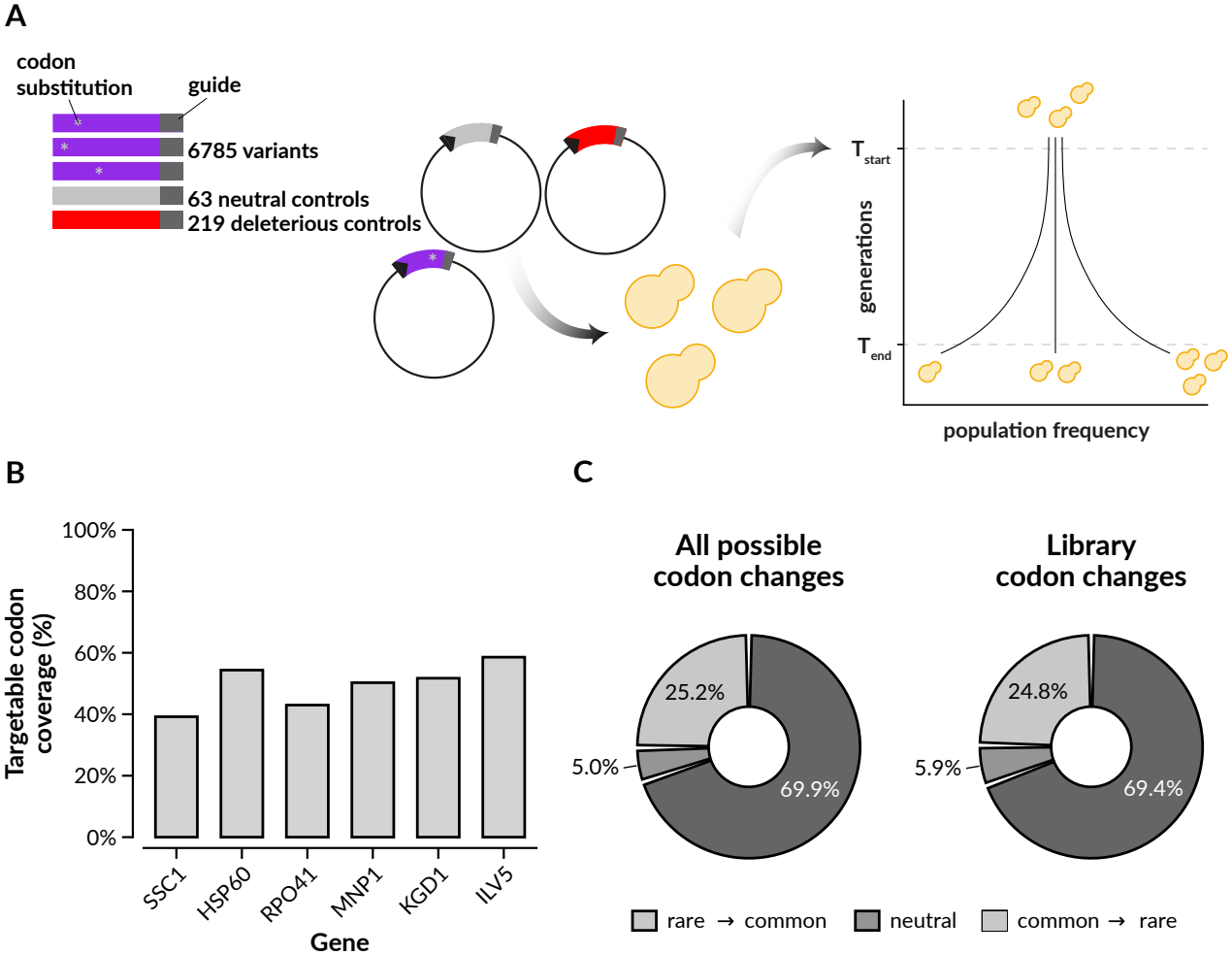
CRISPR-Cas9-retron guide construction and competition of a synonymous codon variant library. A) A library of 7,067 oligos was cloned into an inducible retron scaffold. Yeast expressing Cas9 and reverse transcriptase were transformed and split into two pools for independent editing. Galactose induced multicopy single-stranded DNA (msDNA) repair templates for Cas9 editing. Edited pools were each split into two competition replicates. The four pools were competed and plasmids were recovered and sequenced. B, C) The variant library samples the accessible synonymous substitution space proportionally. B) Fraction of codon sites in each gene accessible to CRISPEY editing. B) Distribution of codon-change directions, classified by relative synonymous codon usage (RSCU), across the theoretical design space (left) and the library (right), pooled across genes. The design space is dominated by common-to-rare substitutions.

We aimed to replace each codon in the genes *SSC1*, *HSP60*, *RPO41*, *MNP1*, *KGD1*, and *ILV5* with each of its synonyms, such that each edited yeast would carry a single synonymous change in one gene. The library was constrained by sequence considerations; an editable position must have a nearby PAM site and the edited sequence must prevent further Cas9 editing to avoid ongoing stress to cells. These constraints led to a variant library that covered approximately 48% (1,942 of 4,057) of codon positions that could, in principle, be exchanged across the genes. In individual genes, coverage ranged from 39% of positions in *SSC1* to 59% in *ILV5* (Figure 1B). Most transcript positions allow for more than one possible codon substitution. Of the 10,650 synonymous substitutions possible across the six genes, 49% were accommodated in the library design.

Because these genes are natively encoded with more common codons as defined by their relative synonymous codon usage (RSCU) values, the set of available synonymous substitutions is skewed toward rarer codons. Around 70% of all possible theoretical changes would swap a more common codon for a rarer one, 25% would do the reverse, and 5% would be neutral. The library design tracked the theoretical design space closely, at 69.4% common-to-rare, 24.8% rare-to-common and 5.9% neutral (Figure 1C). The library, therefore, samples the design space proportionally.

Our final plasmid library included 7,067 donor-guide combinations. Of these, 6,785 targeted the six mitochondrial genes, with some variants introduced by multiple distinct guide sequences; 63 served as neutral controls including non-targeting guides and disruptions of the gene *HO*; and 219 served as deleterious controls that disrupted start codons of genes with known growth defects.

We introduced the plasmid library into a yeast strain carrying an inducible Cas9 and a retron reverse transcriptase. We split the transformants into two editing replicates, induced editing, and split each pool again into two competition replicates. The four pools were grown in dextrose and sampled at generations 5 and 25, a span of 20 generations. Before competing the library, we confirmed that its variants were well represented in the transformed population; all 6,785 plasmids were detected, roughly 54% of them at abundances within two-fold of the sample median, and the read counts per variant replicated well across the two independent editing pools.

### Synonymous codon changes that cause fitness effects cluster within transcripts

To determine fitness effects of synonymous mutations across the six genes of interest, we ran a growth competition assay and collected plasmids from the early and late time points. Sequencing and counting the donor-guide region of the plasmids at both time points gave the abundance of each variant in the pools. We looked for statistically significant differences in variant abundance between the start and end of the assay, and we defined the fitness effect of each synonymous mutation as the log_2_ fold change in abundance between the two time points (Figure S1). Neutral controls, which included 30 non-targeting guides and 33 deletions at the inactive *HO* locus, behaved as expected, with only two variants resulting in slight growth defects. As expected, the 219 deleterious control variants shifted downward, and 21 of them were significantly depleted.

All six genes were sensitive to synonymous codon changes. In line with expectations, the majority of synonymous variants showed no impact on yeast fitness. However, 184 variants exhibited significant fitness effects (Figure S1), representing 172 distinct synonymous codon changes across 124 positions in our gene set.

Impactful codon changes clustered strikingly within each transcript (Figure 2A). A cluster in *SSC1*, from codon positions 125 to 135, included 22 variants that worsened yeast fitness (Figure 2B). Most of these changes were introduced by two distinct variant donor-guide combinations that created the same mutations in the same positions but with a different guide targeting site. We observed near-complete concordance between the two independent edits of each site in this region. Further, a substitution within this window, a change from GGT to GGG at codon position 135, had been tested in our previous screen and showed the same growth defect (Sakharova and Lareau, 2025). Notably, the effects were sequence-specific; most synonymous changes in this region caused growth defects that were supported by two independent edits, but a number of other synonymous changes did not show effects, and this too was reproduced between independent edits.

**Figure 2:**
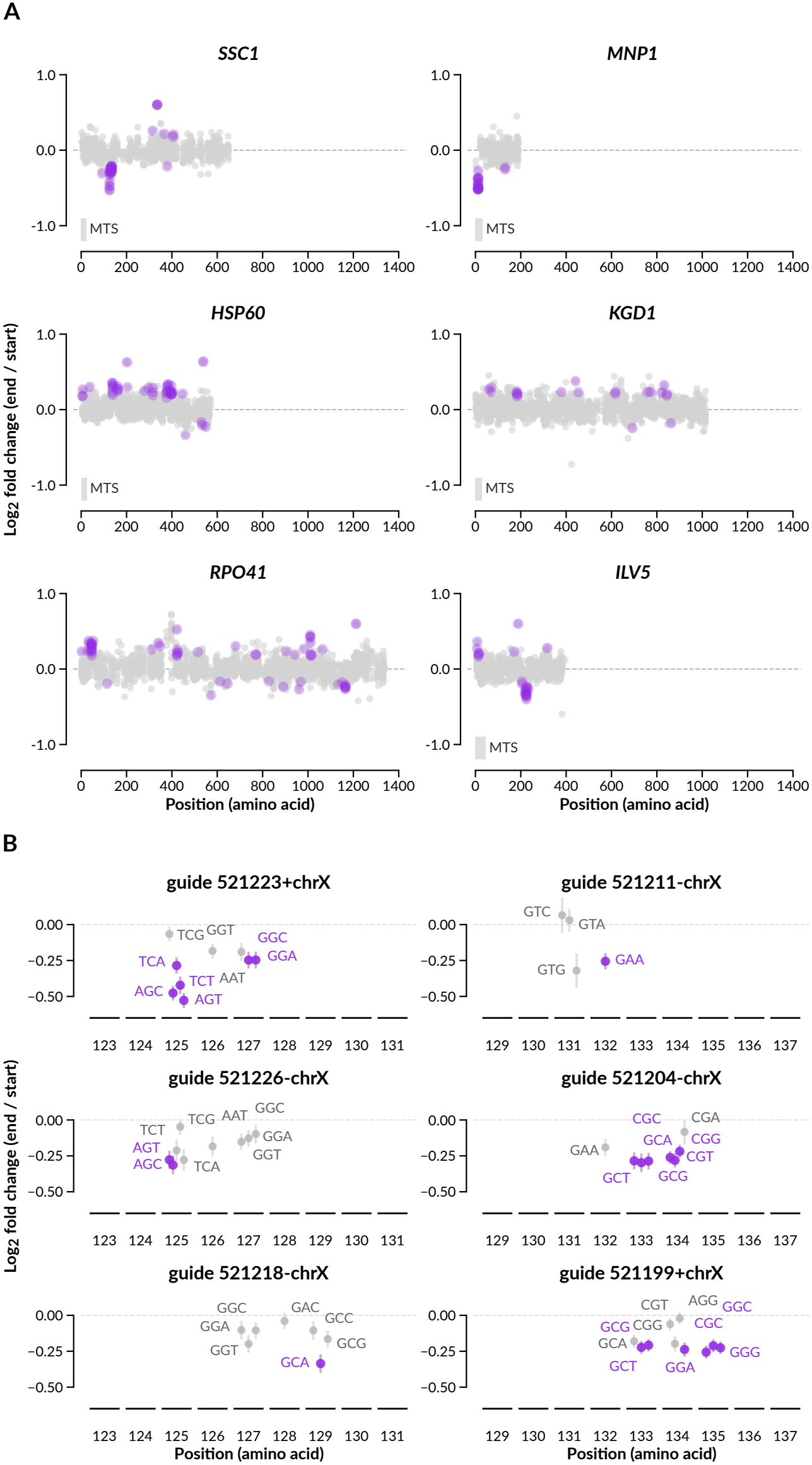
Synonymous codon changes with fitness effects cluster at discrete positions. The Y-axis of all panels shows the log_2_ fold change in variant abundance across 20 generations of the competition assay. Significant variants (DESeq2, *p*_adj_ *<* 0.001) are colored purple. A) All variants plotted by amino acid position within each of the six target genes. Grey bars indicate mitochondrial targeting sequences. Note that *RPO41*’s MTS cleavage boundary has not been experimentally resolved. B) Detail of the *SSC1* cluster at codon positions 125 to 135, plotted by the donor-guide pair used for each edit. Each point is one codon substitution; error bars denote *±* 1 SE.

All of the six proteins in our study are co-translationally imported into mitochondria (Williams *et al*., 2014), raising the possibility that the speed of their translation is important for proper protein folding and import. The cluster of significant mutations in *MNP1* fell within the region encoding its mitochondrial targeting sequence (MTS), while clusters in *SSC1*, *HSP60*, and *ILV5* fell farther downstream. Recently, the folding of nascently translated domains was identified as necessary for the co-translational import of some human mitochondrial proteins; for these proteins, association with the import machinery only began after translating the first several hundred amino acids (Zhu *et al*., 2025). That our clusters fall downstream of the MTS raises the possibility that synonymous codon changes in these regions perturb translation of N-terminal domains whose rate of translation and folding is critical for mitochondrial import.

### The fitness effects of synonymous codon changes are not explained by decoding speed alone

Synonymous substitutions can act directly on translation through their canonical role in tRNA decoding, but they can also alter mRNA structure, protein binding, and other transcript features. To ask whether the fitness effects we measured were related to changes in codon decoding, we calculated the change in relative synonymous codon usage (ΔRSCU) for each substitution (Baeza *et al*., 2024). Positive values indicate a shift toward a more optimal codon and negative values indicate a shift toward a less optimal codon. Because the accessible design space in these genes is dominated by common-to-rare changes, ΔRSCU values skew negative overall.

Among all substitutions with significant effects on fitness, those that increased codon optimality were associated with better fitness (Figure 3A). Such substitutions were beneficial in 39 of 49 cases, compared with 67 of 126 for substitutions toward less optimal codons (*χ*^2^ = 10.3, df = 1, p = 0.001, odds ratio 3.4). Shifts toward common codons therefore improved fitness more often than shifts toward rare codons, whereas swapping to a rarer synonym was about as likely to help growth as to harm it.

**Figure 3:**
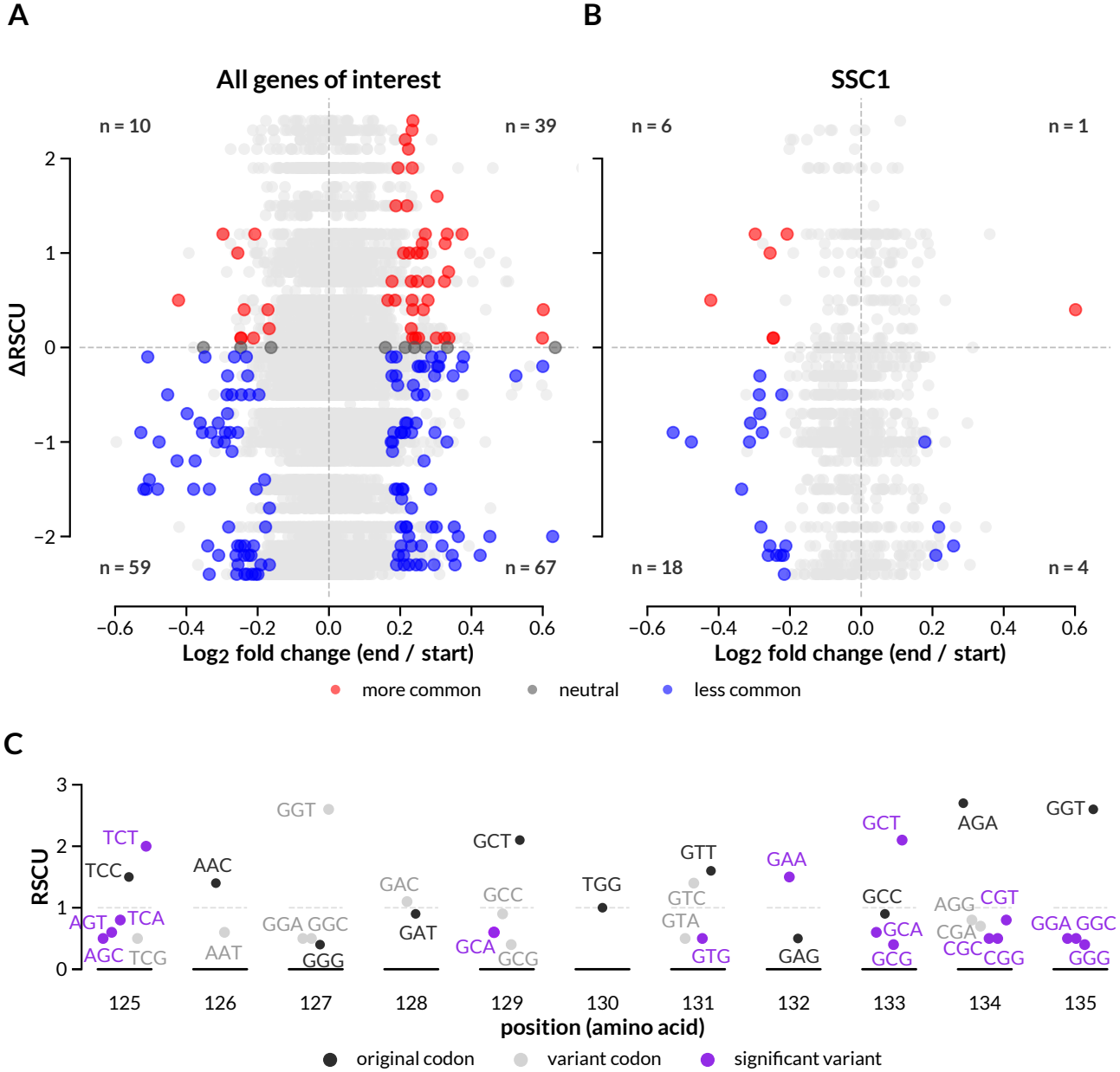
Change in codon optimality corresponds to direction of fitness effect for some genes. A) Change in relative synonymous codon usage (ΔRSCU) plotted against fitness effect for every synonymous substitution across all genes of interest. Fitness is the log_2_ fold change in variant frequency between the end and start of the competition. Colored points are significant variants, grouped by the direction of the codon change: toward a more common codon (red), toward a less common codon (blue), or with no change in optimality (dark grey). B) The same analysis as in (A), shown for *SSC1*. C) RSCU of every synonymous codon at amino acid positions 125–135 of *SSC1*. Black points are the wild-type codon at each position. The dashed line at each position marks RSCU = 1, the value expected if all synonymous codons were used equally. Synonymous variants assayed in our experiment are shown in purple (significant fitness effect) or grey (no significant fitness effect). Significance was defined as DESeq2, *p*_adj_ *<* 0.001. RSCU values from Baeza *et al*. (2024).

This association was not consistent in a gene-by-gene analysis (Figure S2). Only *ILV5* followed the trend in both directions, with optimality-increasing substitutions associated with improved growth and optimality-decreasing substitutions associated with its impairment. All of *MNP1*’s significant variants had a negative ΔRSCU and were deleterious. In *HSP60*, *RPO41*, and *KGD1*, most significant variants improved growth regardless of which way optimality shifted, while in *SSC1*, most significant variants reduced its growth, including 6 of 7 positive ΔRSCU substitutions (Figure 3B). In the cluster of positions with significant growth effects in *SSC1*, changes away from the endogenous codon reduced growth no matter the direction of the change in codon optimality (Figure 3C), including 3 variants with positive ΔRSCU that reduced growth: TCT at serine 125, GAA at glutamate 132, and GCT at alanine 133. This indicates that the exact codon sequence of a region of *SSC1* is strongly constrained but that the constraint does not come from a uniform need for a particular speed of decoding.

Together these results indicate that although codon optimality may contribute to the fitness consequences of synonymous mutations, no single pattern explains their impact. Our experiments are not sufficient to establish a direct role for codon decoding speed, arising from a shift toward a rarer or more common codon, in the fitness effects, and they may point to mechanisms beyond decoding speed alone.

### A single, synonymous mutation is capable of causing broad stress responses in yeast

To confirm the fitness defect of the GGT to GGG variant at *SSC1* codon 135, and to identify the cellular processes it affects, we created yeast strains with this variant and characterized their molecular phenotype by RNA-seq. Using the same CRISPEY editing strategy as before, we introduced the *SSC1* 135 edit in one yeast line and deleted two nucleotides at the *HO* locus in another as a control. Sanger sequencing confirmed the intended edits in three independent isolates of the control and the variant. Isolates were grown in dextrose and bulk RNA was extracted from each and assayed by 3*^′^* end sequencing.

Relative to the *HO* control, 393 genes were upregulated and 159 were downregulated in the *SSC1* 135 mutant (*p*_adj_ < 0.05, log_2_ fold change *≥* 1; Figure 4). *SSC1* transcript levels themselves were not significantly changed, so the variant’s fitness effect does not appear to have come from changes in the abundance of its own mRNA.

**Figure 4:**
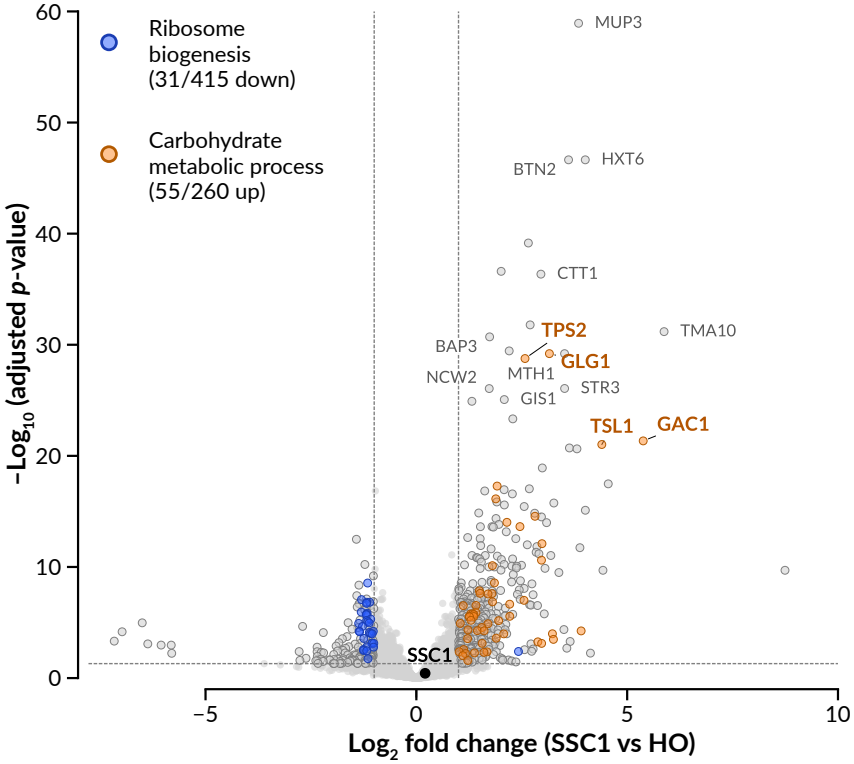
A single synonymous mutation in *SSC1* induces a stress-associated transcriptional program. RNA-seq comparison of the *SSC1* 135 mutant with the *HO* control. Dark borders on points indicate genes whose expression passed the significance threshold (DESeq2, *p*_adj_ *<* 0.05, *|*log_2_ fold change*| ≥* 1). Two genes sets with significant enrichment are colored: carbohydrate metabolic process and ribosome biogenesis.

Gene set enrichment analysis (GSEA) revealed that gene sets related to carbohydrate metabolism, especially glycogen and trehalose synthesis, were enriched among upregulated genes (Figure S3). Gene sets related to ribosome biogenesis and rRNA processing were strongly enriched among downregulated genes. Highlighting carbohydrate metabolism genes on the volcano plot shows that 55 of 260 were significantly upregulated, including the pathway for making and recycling storage carbohydrates (Figure 4). Meanwhile, 31 of 415 ribosome biogenesis genes were significantly downregulated.

These processes are often altered in cell stress responses, so we examined major yeast stress and growth pathways. The *SSC1* 135 mutant activated genes involved in the environmental stress response, the Hsf1-mediated heat shock response, and the cell wall integrity pathway. It also repressed growth-associated programs, including ribosome biogenesis and G1/S and DNA replication. This profile matches the mutant’s reduced growth. Although Ssc1 is the mitochondrial Hsp70 required for matrix protein import, we found no transcriptional signature of mitochondrial stress, including responses to impaired import. Other stress responses, such as the ER unfolded protein response and the integrated stress response, were also not activated.

Consistent with the reduced fitness phenotype we observed for *SSC1* 135, these gene expression changes demonstrate that a single synonymous codon change is enough to push cells into a stressed, growth-limited state.

## Discussion

Synonymous codon changes have long been treated as functionally neutral, but a growing body of work argues that codons are not freely interchangeable. Substitutions can alter translation speed and ultimately protein output. Proteins whose biogenesis depends on precisely timed translation could therefore be especially sensitive to recoding.

Nuclear-encoded mitochondrial proteins, which make up 99% of the organelle’s proteome (Morgenstern *et al*., 2017), are strong candidates for constraints on translation timing. Those that enter through the TOM complex do so as precursor proteins after translation or are imported co-translationally (Chacinska *et al*., 2009; Williams *et al*., 2014). How different classes of clients are recognized and handled remains an active area of research, where the cues are coming into focus. One recent study found that certain mitochondrial proteins require the domains emerging within the first 300 residues to adopt particular conformations in order to pass through the import machinery (Zhu *et al*., 2025) Codon choice, which sets the pace of peptide emergence, is therefore a plausible determinant of whether mitochondrial proteins are correctly targeted and imported.

We conducted a comprehensive screen of synonymous changes in genes encoding six nuclear-encoded mitochondrial proteins: Ssc1, Hsp60, Rpo41, Mnp1, Kgd1, and Ilv5. These genes emerged from our previous screen testing variants across the genome, with just a few positions tested per gene. We reasoned that a more thorough survey of synonymous sites could reveal patterns in the identity and location of consequential positions. Here, we substituted every accessible codon with each of its synonyms and measured the resulting fitness effects in yeast.

We found that 172 codon changes in 124 of the 1,942 targeted sites produced significant effects, confirming that these genes are notably sensitive to codon changes. Many of these hits fell within tight clusters rather than distributing evenly across each transcript, such as a set of mutations spanning residues 125 to 135 in the mitochondrial Hsp70 protein, Ssc1. Many codon changes in this window caused reproducible growth defects, while other changes at the same positions reproducibly had no effect, pointing to narrowly flexible sequence requirements.

We followed up to confirm the impact of a single codon change within this cluster in *SSC1*. Gene set enrichment analysis on expression changes uncovered canonical signs of generalized stress responses in a strain carrying the mutation. Our results provide clear evidence that a single, synonymous codon change is sufficient to interrupt growth in yeast.

These observations prompted questions about the nature of constraints on the sequences encoding Ssc1 and other mitochondrial proteins, as codon substitutions can affect gene expression and function via many distinct steps of the central dogma. A nucleotide change could act on the mRNA itself by disrupting motifs necessary for mRNA localization or by affecting mRNA degradation and thus altering protein output. At the level of translation, a codon substitution could change the rate of translation elongation and thus directly change the amount of protein made per mRNA or the mRNA half-life, in either case leading to the wrong amount of protein. A change in translation speed could also cause misfolding of the protein, perhaps leading to protein that does not function properly or protein that is degraded quickly by the proteosome. Finally, a change in translation speed could disrupt proper co-translational localization or import of the protein.

Co-translational import is a distinctive aspect of these genes’ expression and it could be responsible for constraints on their coding sequences. With this in mind, we considered features that might affect their import. Most clusters of mutations fell downstream of the mitochondrial target sequence (MTS), with the exception of a cluster of significant mutations in the MTS of *MNP1*. In the remaining five proteins, impactful variants clustered further downstream, consistent with the possibility that these changes affect translation speed and thereby disrupt folding of an N-terminal domain required for proper localization to the mitochondrion.

Many synonymous changes alter the speed of translation elongation by switching from fast decoding by an abundant, common tRNA to slow decoding by a rare tRNA, or vice versa. In general, substitutions that introduced a more common codon in the six genes in this study seemed to increase fitness, but this pattern was not true across all positions. Notably, at some positions, substitutions to either a more common codon or a less common codon both decreased fitness. These multidirectional associations point away from a uniform constraint on decoding speed as the sole mechanism underlying the observed fitness effects.

Our results establish that a single synonymous codon substitution—a “silent” mutation—can cause a measurable growth defect, and that genes encoding mitochondrial proteins are distinctly sensitive to these changes. The presence of many sensitive positions in close proximity suggests important functional constraints on the exact nucleotide sequences of these genes. With decoding speed alone insufficient to account for these effects, further work will distinguish among the steps at which a codon change might act.

## Methods

### Library design

To survey the growth effects of synonymous codon changes in *S. cerevisiae*, we evaluated six mitochondrial proteins we previously identified as sensitive to codon changes (Sakharova and Lareau, 2025). We designed a library with the goal of swapping each codon along a transcript with every possible synonym, such that each transcript would contain a single, synonymous mutation. We designed Cas9 donor-guide oligonucleotides as described in Sharon *et al*. (2018). Their 194-nucleotide length accommodated a 20-nt 5*^′^* homology region, a 100-nt variant-specific donor sequence, a 34-nt retron sequence, a 20-nt guide sequence, and a 20-nt 3*^′^* homology region. To avoid any off-target effects, we ran a bowtie alignment against the yeast genome and excluded any non-target region that had a valid PAM site and fewer than three mismatches. To prevent repetitive Cas9 cutting, we made sure that the desired mutation either disrupted the first seven nucleotides of the 3*^′^* end used by the guide or that its PAM site was ablated. To ensure robust oligonucleotide synthesis, we removed any donor-guide that had a repeat length longer than nine nucleotides.

The 100-nt variant sequences were either gene targets or experimental controls. We included 30 random guide oligos that do not target any sites in the yeast genome as CRISPEY/ Cas9 system controls. We also included 33 two-base-pair deletions of the *HO* mating locus as negative controls: these deletions should not cause growth defects in haploid yeast. Finally, we included 219 positive control targets across 70 genes at sites that are known to cause yeast growth defects. These sequences include ATGN to TAA mutations designed to remove any start codons by replacing them with a stop codon or, in the case that there is more than one start codon in a gene, a stop codon and frameshift. Ultimately, we had 6,785 gene-variant inserts and 282 control inserts for a library totaling 7,067 members, which we ordered from Twist Biosciences.

### Library construction

The library was cloned into the retron-scaffolded plasmid pZS165 as described by Sharon *et al*. (2018). Briefly, the donor-guide oligonucleotides were amplified by PCR and integrated into the NotI-digested plasmid with NEBuilder HiFi Assembly. The resulting plasmids were cleaned and concentrated using NEB’s Monarch Spin PCR & DNA Cleanup Kit (5 µg). One microliter of the 65.9 ng/µL library was transformed into Endura Duo *E. coli*, twice over. Electroporation was performed at 1800 V, 200 Ω and 25 µF in 1 mm cuvettes. Outgrowth in the provided recovery medium was performed at 37 °C shaking at 250 rpm for 1 hour. While the bulk of the transformation was incubated on LB + carbenicillin at room temperature overnight at 250 rpm, serial dilutions were plated to determine if the library was transformed efficiently to between 100 and 1000 transformants per donor-guide. As 10^6^ transformants resulted, the library was incubated at 37 °C until it reached an OD_600_ between 1 and 2. Plasmids were recovered using the Qiagen HiSpeed Midiprep kit, and then digested with NotI and CIP to mitigate empty vectors.

The finalized plasmid library, lLFL-MM-001, was cleaned and concentrated for use.

### Pooled yeast transformation and editing

Library lLFL-MM-001 was transformed into yeast using a large-scale lithium acetate protocol (Gietz and Schiestl, 2007). The library was applied to yLFL-HS-000, a BY4742 *S. cerevisiae* strain harboring galactose-inducible Cas9 and retron transcriptase, which was previously integrated into the genome from plasmid pZS157 (Addgene #114454). The entire library was simultaneously selected in SC-URA-HIS + 2% dextrose and plated serial dilutions on the same medium for counts to ensure that the library was represented at least 100 times over. Two million transformants were achieved and carried through to editing.

The yeast library was divided into two editing pools prior to CRISPEY mutagenesis. Each pool was cultured in 200 mL SD-URA/-HIS medium at 30 °C, 250 rpm, with cultures resuspended at an OD_600_ of 0.1 at each transfer. The editing protocol consisted of 24 hours in 2% raffinose to derepress the *GAL* promoters, two successive 24 hour outgrowths in 2% galactose to induce Cas9 expression and retron-mediated donor-template production, and six hours in 2% dextrose to repress editing and allow the yeast to recover. Twenty OD_600_ units were pelleted from each sample and used to evaluate variant representation in yeast before competition.

### Pooled growth competition

The two edited replicates were split into two experimental replicates and carried forward into a competition growth assay. The assay was carried out over three days at 30 °C, shaking at 250 rpm in 200 mL of SC-URA-HIS + 2% dextrose medium. Media were refreshed every five generations by back diluting to an OD_600_ of 0.05. Cultures reached a maximum density of 2.8 OD_600_ units. At 5 and 25 generations, 20 OD_600_ units were collected, pelleted, and frozen at −80 °C as the assay’s start and end timepoints.

### Growth competition sequencing and analysis

To identify variants present in the population, donor-guide sequences were sequenced. First, plasmids were retrieved from the yeast pellets using the Zymo Yeast Miniprep II kit with a digest step of three hours at 37 °C. Plasmids were eluted in 30 µL of nuclease free water following a five minute incubation at 37 °C. Primers oLFL-HS-005 and oLFL-HS-006 were used to amplify donor-guide regions. oLFL-HS-006 is composed of eight primers (expanding their length by a single nucleotide for up to eight extra nucleotides) to introduce diversity for sequencing. NEB’s Q5 HiFi master mix was used for the 12 cycle PCR. Amplicons were column cleaned using NEB’s Monarch Spin PCR & DNA Cleanup Kit (5 µg) and eluted in 35 µL of nuclease-free water after a five minute incubation step. Dual-indexed NEBNext Multiplex Adaptors were added with Q5 HiFi master mix over seven PCR cycles using an annealing temperature of 70 °C. PCR products were purified with SPRIselect DNA Size Selection Reagent, 5mL (Beckman Coulter) at a 0.75 X volume, according to the manufacturer’s protocol. DNA was eluted in 25 µL of nuclease-free water and assessed for size and concentration on an Agilent Tapestation 4150 using HS D1000 ScreenTape.

All samples were sequenced together as 100 bp single-end reads on two lanes of a NovaSeq X flow cell, generating approximately 1.5 billion clusters. Sequencing was performed through the San Francisco Genomics Platform at CZ Biohub. Sequences were aligned to our donor library using Bowtie2 with the following parameters: -n 2 −l 58 -best -trim5 28. The 28 base pairs trimmed from the reads correspond to the vector-annealing region of the primer, just outside of the donor region. Reads that aligned to the start of the donor sequence (reference position 21) with a full-length, gapless match across the first 72 nucleotides were counted toward that variant. These parameters resulted in ∼14 to 87 million legitimate reads per sample.

### Growth competition DESeq2 analysis

To identify synonymous variants that changed in abundance from the start point to the end point populations, variant count data were analyzed with DESeq2. Seven of the initial eight collected samples were analyzed because DNA extraction from one start point pool failed. We therefore included the two independently edited pools as a model term to account for differences between pools, while the timepoint term was included to test for changes in abundance between the start and end points of the competition growth assay. Variants were required to have *≥* 10 reads in at least one of the seven samples to be included; all 6,785 variants passed this filter. The significance threshold was set at an adjusted *p*-value < 0.001.

### SSC1 135 variant design and construction

To generate the synonymous variant *SSC1* 135, we introduced a T-to-G substitution at nucleotide position 405, corresponding to codon 135 (GGT→GGG). A donor-guide plasmid was created by cloning the PCR-amplified synthetic DNA fragment oLFL-MM-341 (gBlock, IDT) into plasmid pZS165 (Addgene #114451) using NotI-HF digestion (NEB) followed by Gibson HiFi assembly (NEB), as previously described (Sharon *et al*., 2018). Constructs were transformed into EnduraDuo *E. coli* (Biosearch Technologies, 60242-1), and colonies were selected on LB-carbenicillin plates. The resulting plasmid (pLFL-MM-059) was sent to Plasmidsaurus for Nanopore sequence verification.

### SSC1 135 yeast transformation and editing

Plasmid pLFL-MM-059 was transformed into yLFL-HS-000, a BY4742 (S228C) *S. cerevisiae* strain harboring galactose-inducible Cas9 and retron transcriptase, which had previously been integrated into the genome using plasmid pZS157 (Addgene #114454) (Gietz and Schiestl, 2007). Successful transformants were selected with synthetic medium lacking uracil and histidine (SC-URA-HIS) supplemented with 2% dextrose.

To induce CRISPEY-mediated editing, yeast were grown successively in SC-URA-HIS liquid culture supplemented with 2% raffinose and then 2% galactose, followed by recovery in the same medium supplemented with 2% dextrose, as described in Sharon *et al*. (2018). Individual colonies were isolated by plating the recovered cultures on SC-URA-HIS supplemented with 2% dextrose. Isolates were screened by PCR and Sanger sequencing at the *SSC1* (YJR045C) locus using primers oLFL-MM-330 and oLFL-MM-331. Three independent clones (yLFL-MM-064, yLFL-MM-065, and yLFL-MM-066) carrying the desired mutation were identified and used as biological replicates for RNA-seq.

### RNA-seq and analysis

Total RNA was extracted from the clones using the Zymo Research YeaStar RNA Kit (R1002), including DNase I treatment, and elution in 60 µL nuclease-free water. RNA samples were submitted to Plasmidsaurus for library preparation and single-end RNA sequencing. Briefly, Plasmidsaurus generated stranded 3*^′^* RNA-seq libraries using an oligo-dT primer, and unique molecular identifiers (UMIs) were incorporated for PCR deduplication.

Raw reads were assessed with FastQC (v0.12.1), followed by adapter trimming and quality filtering with fastp (v1.1.0). Quality-control results were summarized using MultiQC (v1.33). Filtered reads were aligned to the *S. cerevisiae* R64-1-1 reference genome with Bowtie2 (v2.5.5) and its default parameters. PCR duplicates were removed using UMI-tools (v1.1.6; default settings). Gene expression was quantified using featureCounts (v2.1.1) with forward-stranded counting and fractional assignment of reads mapping to multiple loci. Counts were summarized by systematic gene name using the *S. cerevisiae* GTF annotation.

The resulting gene-level count matrix was analyzed for differential expression with DESeq2 (v1.38.0) in R (v4.2.3). Genes with at least 10 counts in at least three samples were retained, and all strains were fit in a single model. Genes with a Benjamini-Hochberg adjusted *p*-value < 0.05 and absolute log_2_ fold change *≥* 1 were considered differentially expressed. Gene set enrichment analysis was performed with GSEApy (v1.1.13) on genes ranked by the DESeq2 Wald statistic, using GO gene sets from g:Profiler (10–500 genes per set, 1,000 permutations, FDR < 0.05).

## Acknowledgments

This work was supported by a grant to L.F.L. from the National Institute of General Medical Sciences (R01GM132104) and by gifts from the Rose Hills Foundation, the Shirl and Kay Curci Foundation, and the Chan Zuckerberg Biohub. M.V.M. was supported by a training grant from the National Institute of General Medical Sciences (T32GM007232) and by an ARCS Foundation Fellowship. H.S. was supported by the Department of Defense through the National Defense Science & Engineering Graduate Fellowship (NDSEG) Program.

## Supplementary figures

**Figure S1:**
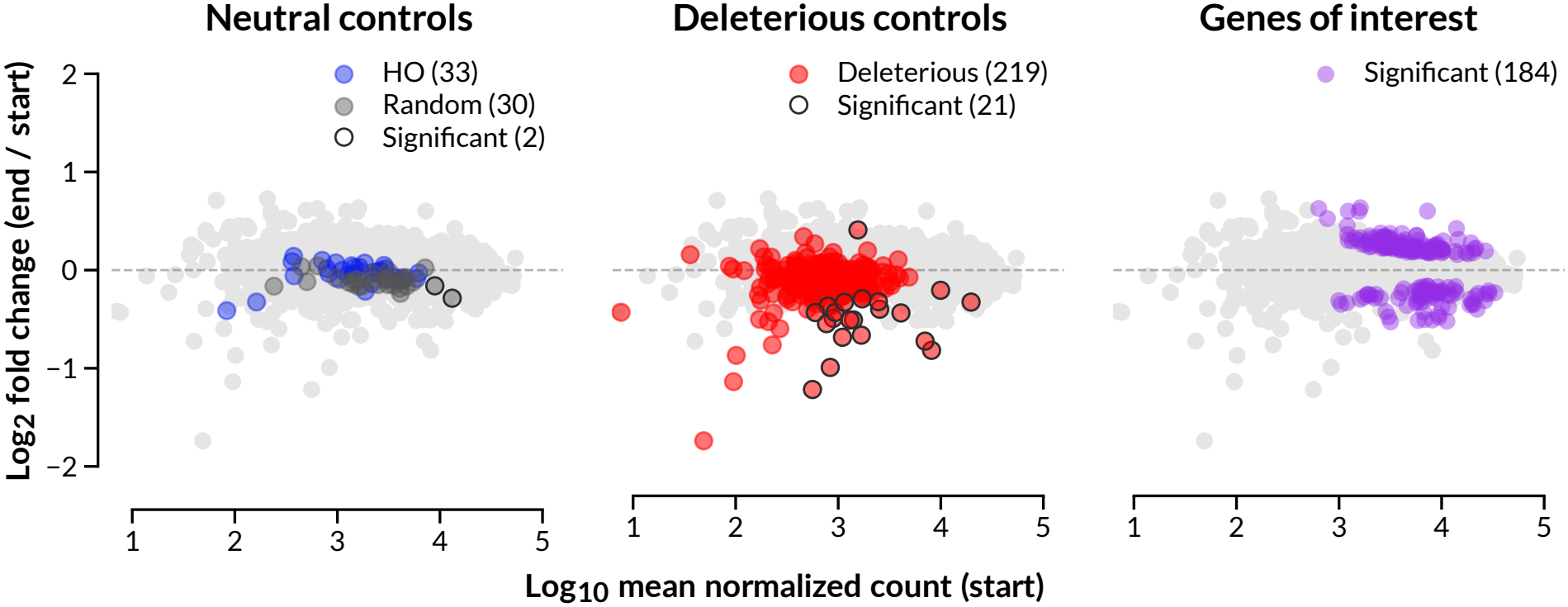
Library controls demonstrate detectable yeast fitness effects. Log_2_ fold change in variant abundance across 20 generations of the competition assay plotted against mean normalized read count at the start of the competition. Significant variants (DESeq2, *p*_adj_ *<* 0.001) are circled among the subset of variants highlighted in each panel. Left: neutral controls, composed of deletions at the inactive *HO* locus (blue) and non-targeting guides (dark gray). Center: deleterious controls, disrupting the start codons of essential genes or genes with known fitness effects (red). Right: synonymous variants in genes encoding mitochondrial proteins (purple).

**Figure S2:**
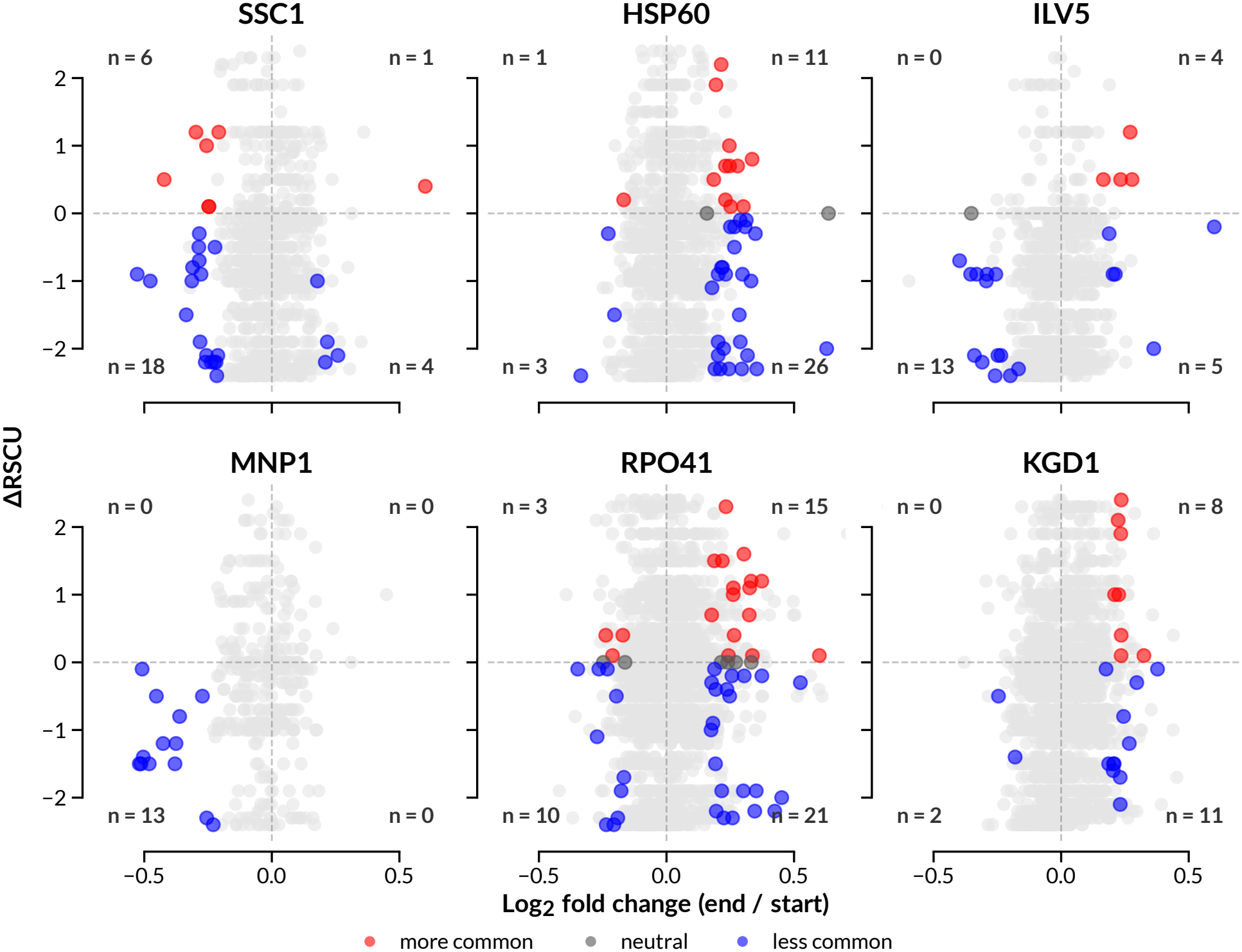
Gene-by-gene plots of ΔRSCU compared with fitness in six mitochondrial proteins. Change in relative synonymous codon usage (ΔRSCU) plotted against fitness effect for every synonymous substitution in each gene. Fitness is the log_2_ fold change in variant frequency between the end and start of the competition. Colored points are significant variants, grouped by the direction of the codon change: toward a more common codon (red), toward a less common codon (blue), or with no change in optimality (dark gray).

**Figure S3:**
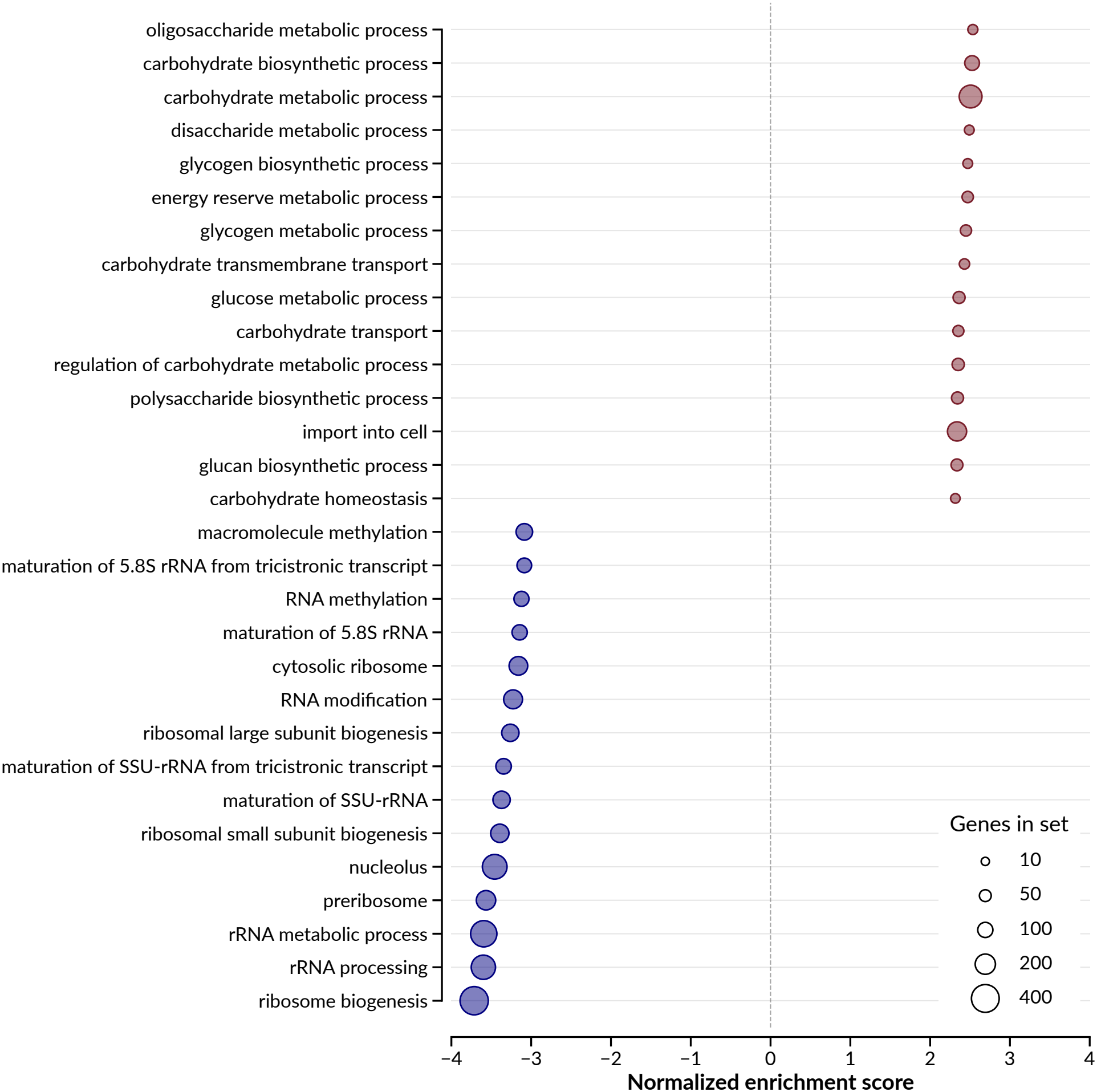
Gene set enrichment analysis of gene expression changes in *SSC1* mutant. Genes were ranked by DESeq2 Wald statistic. The plot displays the 15 gene sets with the highest and lowest normalized enrichment scores. Point size shows the number of genes in each set. Every gene set shown has FDR *<* 0.05.

## Notes

### Competing Interest Statement

The authors have declared no competing interest.

